# CytoTSeg: Efficient Segmentation for Single-Cell Imaging Cytometry via Teacher–Student Learning

**DOI:** 10.64898/2026.12.02.770805

**Authors:** Seyedpouria Laghaee, Sourabh Das, Stavros Stavrakis, Andrew deMello, Manfred Claassen

## Abstract

Accurate and efficient cell segmentation is a key requirement for large-scale image-based analysis of cellular populations. Segmentation accuracy directly affects image-derived measurements such as cell area and shape, as well as downstream phenotyping and classification, whereas segmentation efficiency determines whether these analyses can be performed in real time. Although large generalist deep-learning models can achieve strong segmentation performance, they are often far too computationally expensive for use in high-throughput (thousands of cells per second) workflows and are therefore commonly viewed as impractical for real-time deployment.

Here, we present CytoTSeg, a teacher–student segmentation approach for generalist deep learning in real-time applications. CytoTSeg leverages a high-capacity teacher model to generate pseudo-labels for unlabeled cytometry images, with a lightweight U-Net student being trained to reproduce the teacher’s segmentation behavior at a much lower computational cost. Such an approach allows the application of accurate, yet computationally demanding, segmentation models to real-time analytical problems since knowledge can be efficiently transferred to compact architectures. Across four public datasets spanning diverse cytometry modalities, acquisition settings, and disease contexts, the selected student models achieved segmentation quality that closely matched the teacher while containing only 1,284–9,672 trainable parameters, compared with 6.6 million parameters for the Cellpose Cyto2 teacher. Under identical GPU benchmarking conditions, the student models delivered more than three orders of magnitude faster inference and segmented 2,000 images in less than two seconds. Morphological features and downstream classification performance derived from student-generated masks remained closely aligned with teacher-based results. Furthermore, some smaller student models with reduced segmentation overlap still retained useful downstream classification performance, indicating that the required segmentation fidelity can depend on the downstream analytical task.

Together, these results demonstrate that teacher–student distillation enables fast and scalable cell segmentation compatible with real-time cytometry workflows, with potential to support future on-the-fly morphological analysis, identification of abnormal cells, and downstream cell sorting.

## 1 Introduction

Imaging flow cytometry (IFC) combines the high-throughput features of conventional flow cytometry with the imaging capabilities of optical microscopy, enabling the rapid acquisition of large numbers of single-cell images per unit time. Each single-cell image may include brightfield, darkfield, scatter or fluorescence information, making IFC a versatile platform for both labeled and label-free single-cell analyses [1–5]. For blood-based applications, this combination of high-throughput measurement and image-level morphological information enables large cell populations to be screened within a practical time frame, with potential utility for identifying rare abnormal cells and characterizing heterogeneous cellular phenotypes [1, 6]. High throughput is particularly important in diagnostic applications because examining large numbers of cells within a short time increases the likelihood of detecting low-frequency abnormal populations and supports more robust patient-level measurements by sampling larger numbers of cells [7]. Deformability cytometry (DC) is a related single-cell analysis method in which flowing cells are imaged as they experience controlled hydrodynamic or mechanical stresses. Here, recorded cell images capture not only cellular morphology but also a cell’s biomechanical response to deformation, providing an additional layer of information beyond conventional imaging. Since cellular mechanical properties have been linked to a variety of physiological and pathological states, several studies have explored whether image-derived deformation measurements can serve as informative markers for supervised tasks such as classification, phenotyping, or disease-related prediction [7–12]. Accordingly, mechanical phenotyping based on cellular deformability may provide complementary label-free information for blood-cell characterization in disease-related applications, including chronic lymphocytic leukemia and myelodysplastic syndrome [7, 10]. Together, IFC and DC therefore provide high-throughput, information-rich measurements that can support automated cellular phenotyping, classification, and disease-related analysis and motivate analytical workflows capable of operating in real time. Here, real-time processing refers to computational analysis that keeps pace with image acquisition, such that information extracted from acquired cells becomes available during the acquisition workflow for immediate downstream analysis or cell sorting [7, 10, 13].

Accurate cell segmentation is a central requirement in IFC and DC, with the segmentation mask defining the cell boundary and thus the extraction of cell area, shape, and deformation. Accordingly, segmentation is not a mere preprocessing step but a key determinant of the reliability and utility of the entire analytical pipeline. In recent years, deep learning has become a standard method for this task, with U-Net-based architectures being widely adopted because of their strong performance in biomedical image analysis [14, 15]. In this context, a U-Net is a deep-learning architecture designed to identify objects within an image by assigning image pixels to the target object or the surrounding background, making it particularly suitable for cell segmentation [14]. More recently, generalist models such as Cellpose, which are also based on a U-Net-style encoder–decoder design, have demonstrated robust segmentation performance across diverse cell types and imaging modalities, suggesting strong potential for use in IFC- and DC-based workflows [16, 17]. That said, in high-throughput cytometry pipelines, segmentation accuracy alone is not sufficient: the computational workflow must also keep pace with the rate of image acquisition [5, 7]. Whilst computationally demanding segmentation models are practical in applications such as histopathology or multiplexed tissue imaging, where acquisition is slower and analysis is typically performed offline, IFC and DC generate single-cell images at rates up to half a million images per second [18]. As a result, computational efficiency becomes a far more pressing constraint, and the improved generality of models such as Cellpose comes at the cost of reduced real-world utility. A key challenge in IFC/DC analysis is, therefore, finding a favorable balance between segmentation accuracy and inference speed.

Although several studies have explored lightweight segmentation networks for single-cell imaging, most still rely on manually curated pixel-level cell segmentation annotations for training, refinement, and/or dataset adaptation. More recently, generalist and foundation-model-based segmentation approaches such as Cellpose [16], Cellpose-SAM [17], and Segment Anything for Microscopy [19] have demonstrated strong performance across diverse imaging modalities and biological systems. Unfortunately, these models are computationally demanding and thus not ideally suited for real-time deployment in high-throughput workflows. Generating annotations remains expensive and time-consuming, and these problems become even more pronounced when models are applied to images acquired using different instruments or techniques [20]. Variations in contrast, magnification, illumination, and background appearance may reduce model robustness and often necessitate new rounds of manual labeling [19]. In addition, prior studies have rarely systematically examined how far segmentation architectures can be reduced while still preserving sufficient quality for practical use. Similarly, lightweight models are often reported without clear comparison to stronger reference methods and without explicitly relating inference speed to image acquisition rates [21]. As a result, it remains unclear how much model compression is possible before segmentation quality becomes insufficient and whether existing fast segmentation approaches are truly adequate for high-throughput IFC/DC workflows. This continued dependence on human annotation, together with the limited analysis of speed–quality trade-offs, restricts scalability and weakens the promise of broadly deployable, label-free analysis pipelines.

Knowledge distillation is a machine-learning strategy in which a compact student model is trained to reproduce the behavior of a larger and more accurate teacher model. Originally introduced by Hinton *et al*. [22] as a means of transferring knowledge from computationally expensive models into smaller networks suitable for deployment, this approach often enables substantial reductions in memory and inference cost while preserving much of the teacher’s predictive performance [23]. Since its introduction, teacher–student learning has been successfully applied across diverse machine-learning domains, including computer vision, speech recognition, natural language processing, and medical image analysis. Consequently, knowledge distillation provides an attractive framework for applications where both predictive performance and computational efficiency are required [22, 23].

While knowledge distillation has become a widely adopted strategy for model compression, its application to real-time cell segmentation remains largely unexplored. For example, a recent study distilled a ResNet50 classifier into a compact student network of ∼ 5,700 parameters and deployed it on FPGA hardware for label-free lymphocyte classification [24]. However, that work addressed classification on a single dataset with manually designed student architectures. It therefore remains unclear how distillation can be applied to cell segmentation, how compact the student can be made across different cytometry modalities, and whether distilled masks preserve the morphological information needed for downstream analysis. Here, we introduce CytoTSeg, a teacher–student framework for cell segmentation in IFC and DC (Fig. 1). Specifically, CytoTSeg uses a strong segmentation model such as Cellpose as a high-capacity teacher that automatically generates segmentation masks for previously unlabeled cytometry images, thereby reducing the need for extensive manual mask annotation. Such automatically generated masks act as pseudo-labels, supervisory labels produced by the teacher rather than by human experts. A lightweight U-Net student is then trained to reproduce the segmentation behavior of the teacher, while operating at substantially lower computational cost. This design transfers segmentation knowledge from a large and accurate model into a compact architecture better suited for high-throughput deployment. Using such a framework, we investigate how far the U-Net architecture can be reduced, whilst still providing sufficient segmentation quality for practical use. Additionally, we evaluate the trade-off between model size, runtime, and segmentation accuracy across multiple public datasets spanning different measurement settings and applications and further assess whether the resulting compact student models remain adequate for downstream supervised tasks.

**Figure 1.**
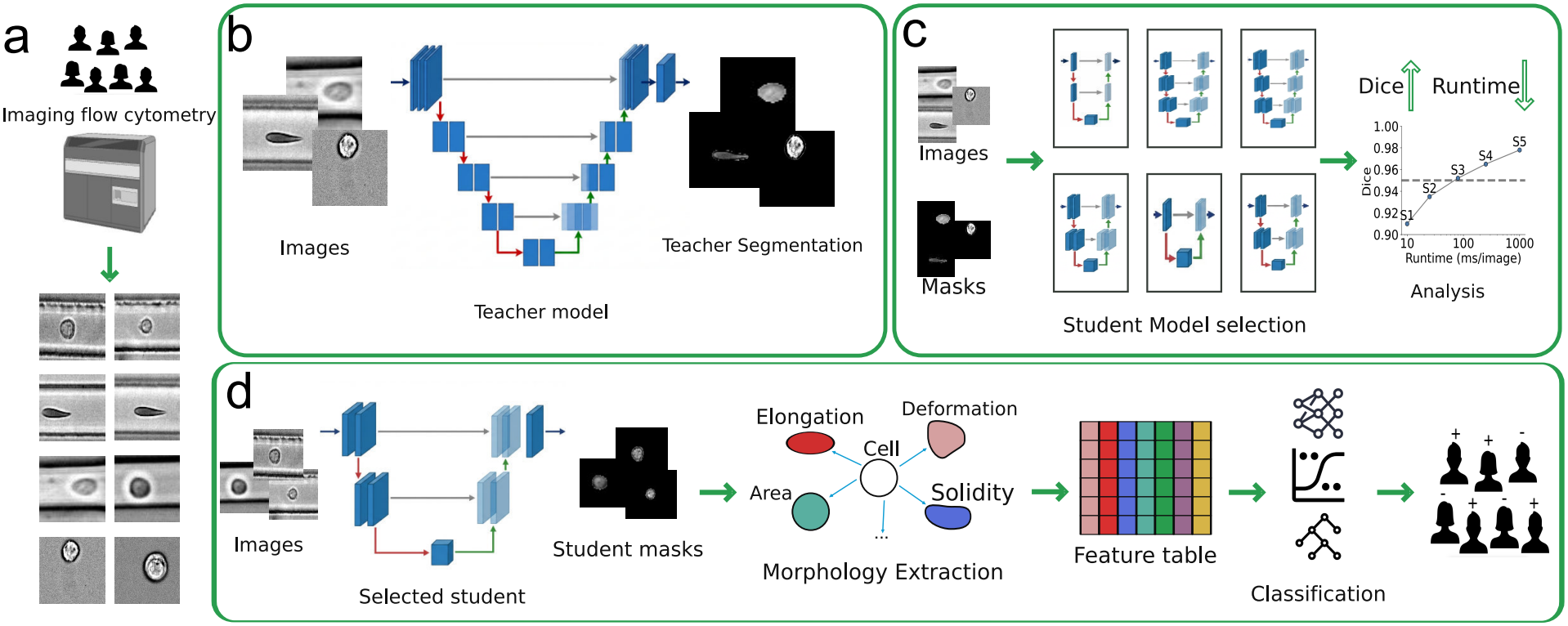
Overview of the CytoTSeg framework for analysis of imaging flow cytometry and deformability cytometry data. (a) Single-cell images are acquired using imaging flow cytometry or deformability cytometry. (b) A high-capacity teacher model generates segmentation masks that serve as pseudo-labels for subsequent student-model training. (c) A family of lightweight U-Net student architectures is evaluated to identify compact models that balance segmentation quality and computational efficiency, with model selection considering Dice score and runtime. (d) The selected student model performs fast cell segmentation, after which morphology descriptors such as area, elongation, deformation, and solidity are extracted and aggregated into a feature table for downstream classification. This workflow transfers segmentation knowledge from a computationally demanding teacher to a compact student architecture suitable for high-throughput and real-time cytometry analysis.

## 2 Results

### 2.1 CytoTSeg transfers segmentation knowledge into compact student models

We developed a teacher–student deep learning framework for cell segmentation in imaging flow cytometry and deformability cytometry workflows. The framework consists of two primary stages. In the first, a set of candidate teacher models is evaluated to identify the most suitable segmentation source for the considered cytometry data. Candidate methods included classical image-processing approaches, such as histogram-based segmentation and watershed segmentation, as well as several deep learning-based Cellpose models [16, 17, 25, 26]. Candidate teacher model performance is assessed against human-annotated reference masks, and the best-performing model in this comparison is selected as the teacher for the subsequent distillation pipeline. In the second stage, the selected teacher model is used to automatically generate segmentation masks for single-cell images, serving as pseudo-labels for training a lightweight U-Net student. To improve the quality of this supervision, a mask-cleaning step was applied to remove implausible or low-quality segmented objects, including objects that were too small, highly irregular, strongly elongated, or located in problematic border regions. This filtering retained cleaner masks with more realistic morphologies and reduced the influence of obvious segmentation artifacts, such as debris-like background detections, small attached fragments or protrusions, merged cells, and strongly distorted or truncated masks, during student training. The student model was then trained to reproduce the teacher’s segmentation behavior at substantially lower computational cost. Together, these components define CytoTSeg.

### 2.2 Teacher-model selection

To identify an effective teacher for the CytoTSeg framework, we compared several candidate segmentation models across all four datasets. The aim of this benchmark was not to identify a universally optimal segmentation model, since the best-performing model may vary with cell type, imaging modality, and acquisition conditions. Rather, we sought to identify a strong common teacher for the diverse cytometry datasets considered in this study, which could subsequently provide pseudo-labels for student-model training. The evaluated approaches included classical image-processing baselines as well as several deep learning-based Cellpose models, with performance being assessed against human-annotated reference masks (1,000 images from each dataset, annotated by two annotators). The teacher-selection stage therefore determined which of the evaluated methods provided the strongest average agreement with the human-annotated reference masks across the datasets considered here.

Cellpose Cyto2 achieved the strongest overall performance, yielding the highest average Dice and IoU scores across datasets, with the Cellpose Yeast model showing almost comparable performance (Fig. 2a). In contrast, histogram-based segmentation and watershed segmentation yielded substantially lower Dice and IoU scores across the evaluated datasets. Accordingly, Cellpose Cyto2 was selected as the teacher model for the remainder of the study. In addition to the segmentation accuracy, the morphology-based comparisons further demonstrated that Cellpose Cyto2 masks preserved the two most informative shape descriptors, area and deformation, showing close agreement with the human annotations across both DC and IFC datasets (Fig. 2b–c). The Cyto2 model masks appear stable and constitute visually plausible segmentation across heterogeneous cytometry images and acquisition conditions (Fig. 2d). For detailed per-dataset benchmarking results and additional morphology-feature comparisons see the Supplementary Information.

**Figure 2.**
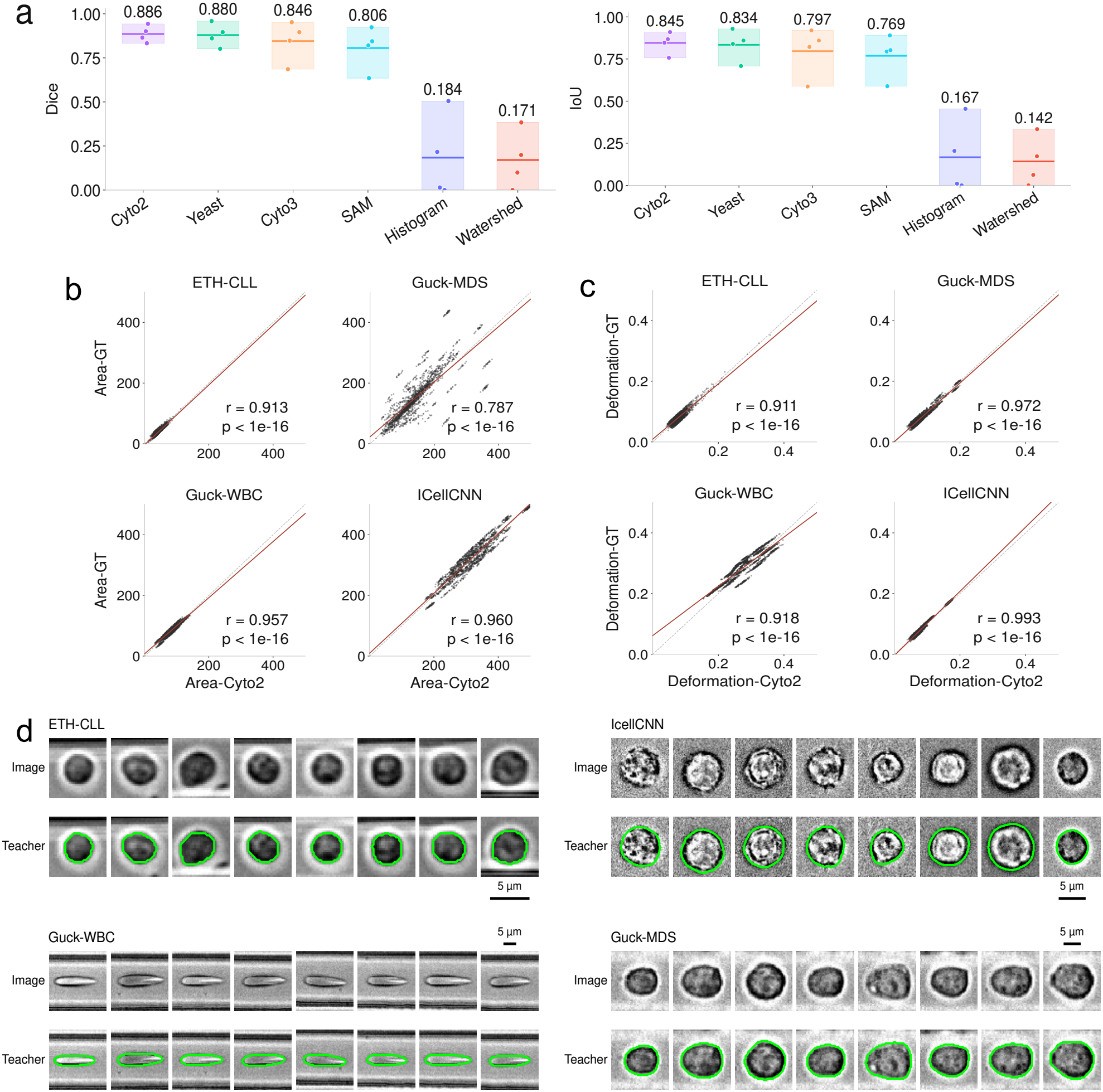
Teacher-model evaluation and morphology agreement with expert annotations. (a) Candidate segmentation models were evaluated across the four datasets using Dice score and intersection over union (IoU). Individual points represent dataset-specific results, while the distributions summarize performance across datasets. Cellpose Cyto2 achieved the highest average Dice and IoU and was therefore selected as the common teacher for the subsequent distillation analysis. (b,c) Agreement between morphology measurements obtained from Cyto2 masks and human-annotated ground-truth (GT) masks for cell area (b) and deformation (c). Pearson correlation coefficients and corresponding *p*-values are shown for each dataset. (d) Representative brightfield images from the four datasets together with Cyto2-derived segmentation contours, illustrating segmentation across different cell morphologies, image contrasts, and acquisition conditions. Scale bars represent 5 *µ*m. Additional per-dataset segmentation results and morphology comparisons are provided in the Supplementary Information.

### 2.3 Trade-off between segmentation quality and model size

Having selected Cellpose Cyto2 as the teacher model, we next investigated how aggressively the student architecture could be compressed whilst retaining acceptable segmentation performance. Teacher-generated masks were used as supervision for training a diverse family of lightweight student networks. To identify efficient student architectures, we systematically explored a family of lightweight U-Net-style models that varied in network depth (1–4 levels) and number of base feature channels (1–32); two parameters that directly determine model complexity (Fig. 3).

**Figure 3.**
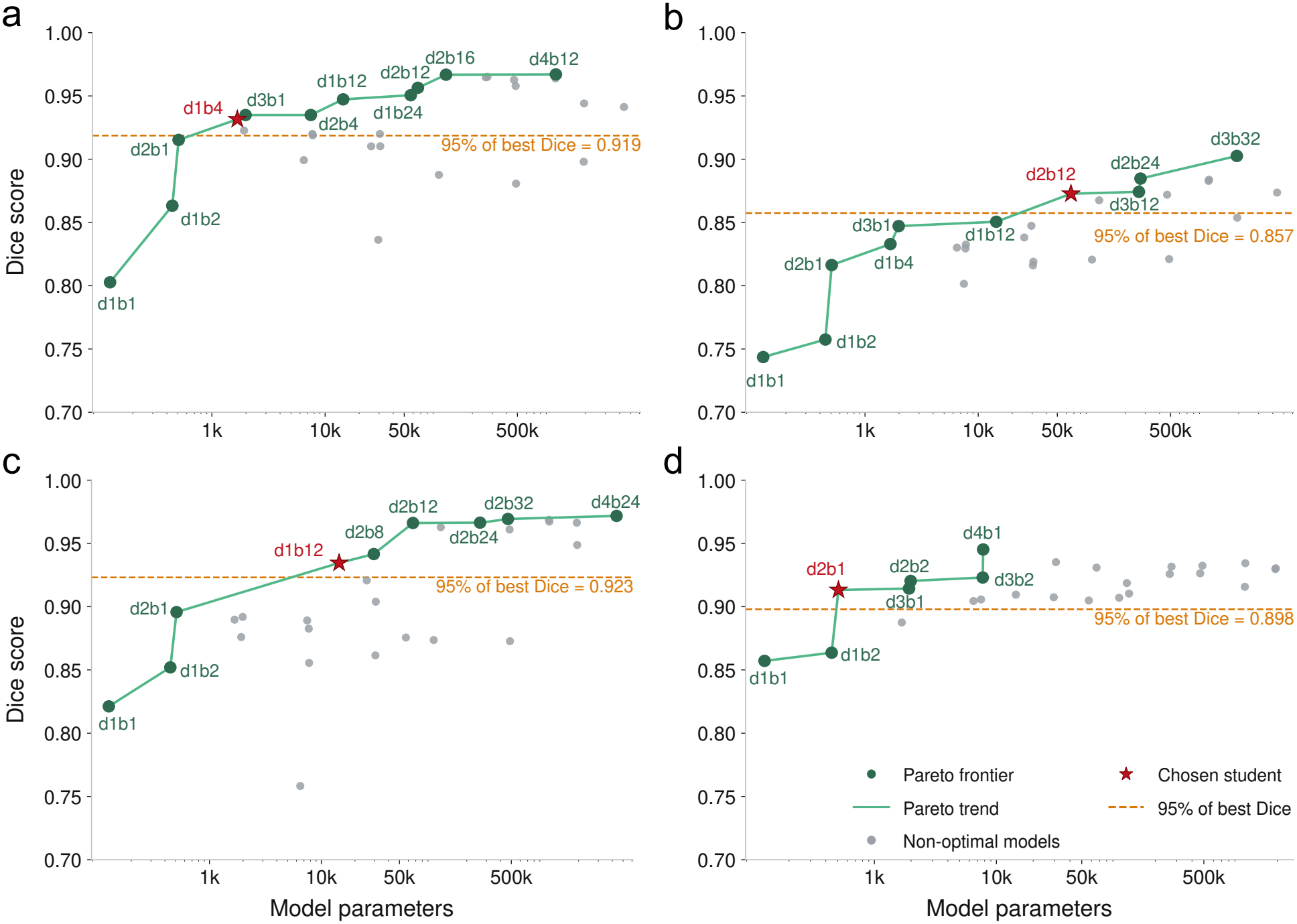
Trade-off between segmentation performance and student-model complexity across datasets. Dice score is plotted against the number of model parameters for the explored lightweight U-Net-style student architectures in (a) ETH-CLL, (b) Guck-MDS, (c) Guck-WBC, and (d) ICellCNN-SS. Gray points denote all evaluated models, whereas the green line and green markers indicate the Pareto-optimal architectures for which no smaller model achieved an equal or better Dice score. The orange dashed line marks 95% of the best Dice score obtained for the respective dataset, and the red star highlights the selected final student model, defined as the smallest Pareto-optimal architecture exceeding this threshold. Across all datasets, Dice score improved rapidly with increasing model capacity at small model sizes and then entered a saturation regime in which substantially larger models yielded only marginal gains. The selected students therefore preserved near-maximal segmentation performance while using far fewer parameters than the Cyto2 teacher. Differences in the selected architectures across datasets further indicate that the optimal student design is data-dependent rather than universal.

This strategy generated a broad architecture space spanning roughly three orders of magnitude in parameter count, from fewer than 50 to approximately 1 million parameters, with each candidate model being trained by distillation from Cellpose Cyto2 and evaluated on a held-out test set using the Dice score as the primary segmentation metric. Across all datasets, the Dice score increased rapidly with the initial increase in model capacity, followed by a clear saturation regime in which substantially larger models provided only marginal gains. Accordingly, the Pareto frontier identified the set of architectures for which no smaller model achieved an equal or better Dice score, defining the optimal trade-off between compactness and segmentation quality.

Final student models were selected directly from the Pareto frontier using a quality-preserving threshold criterion: for each dataset, we chose the smallest model reaching at least 95% of the best student’s Dice score. Although this threshold is user-defined, it provides a practical operating point that keeps the selected model close to the best-performing configuration, whilst still prioritizing compactness and speed. Additionally, it can be adjusted depending on application-specific requirements such as stricter segmentation quality or faster inference. The selected students were typically shallow architectures with modest channel widths, confirming that high segmentation quality can be maintained when using significantly fewer parameters than the Cellpose teacher (Fig. 3). More broadly, these results show that for brightfield cytometry images, a compact student distilled from a strong teacher can preserve near-teacher segmentation quality, while avoiding both the computational overhead of large generalist deep learning models and the limited robustness of classical segmentation approaches. Importantly, the selected architecture differed across datasets, indicating that the optimal student design is data-dependent rather than universal and reflecting differences in segmentation difficulty arising from cell morphology, image dimensions, contrast, channel-background visibility, cell size, contour clarity, and morphological heterogeneity. Overall, this analysis confirmed that near-maximal segmentation performance can be achieved with compact student architectures, with suitable models typically containing on the order of 1,284–9,672 trainable parameters, compared with the 6.6-million-parameter Cellpose Cyto2 teacher model.

### 2.4 Performance of downstream classification tasks of student models

We assessed whether the substantial reduction in model size and runtime compromises the downstream analytical utility of the resulting masks. To address this, we extracted morphology features from teacher- and student-derived masks separately and evaluated downstream classification performance across datasets representing distinct disease-classification and cell-phenotyping tasks, including Sézary syndrome, chronic lymphocytic leukemia, myelodysplastic syndrome, and heterogeneous white blood cell populations. Classification based on student-derived masks closely matched teacher-based results in both F1 score and AUC (Fig. 4a–b). In two datasets (Guck-WBC and ICellCNN-SS), performance was identical, whereas in the remaining datasets, the differences were small and did not indicate a systematic loss of predictive information. In one case, the student even slightly outperformed the teacher, reflecting the benefit of dataset-specific distillation and adaptation of the compact model to the target image domain. Together, these results indicate that the distilled student models preserve the mask information required for robust downstream phenotyping and classification. Both per-image runtime and the total runtime required to segment 2,000 images with the selected student models were reduced by over three orders of magnitude compared with the teacher (Fig. 4c–d). Across all datasets, the student models achieved markedly faster inference than the teacher while completing segmentation of 2,000 images in less than 2 seconds. These results confirm that the selected student models are not only computationally efficient relative to the teacher but also sufficiently fast in absolute terms to support high-throughput and real-time cytometry workflows.

**Figure 4.**
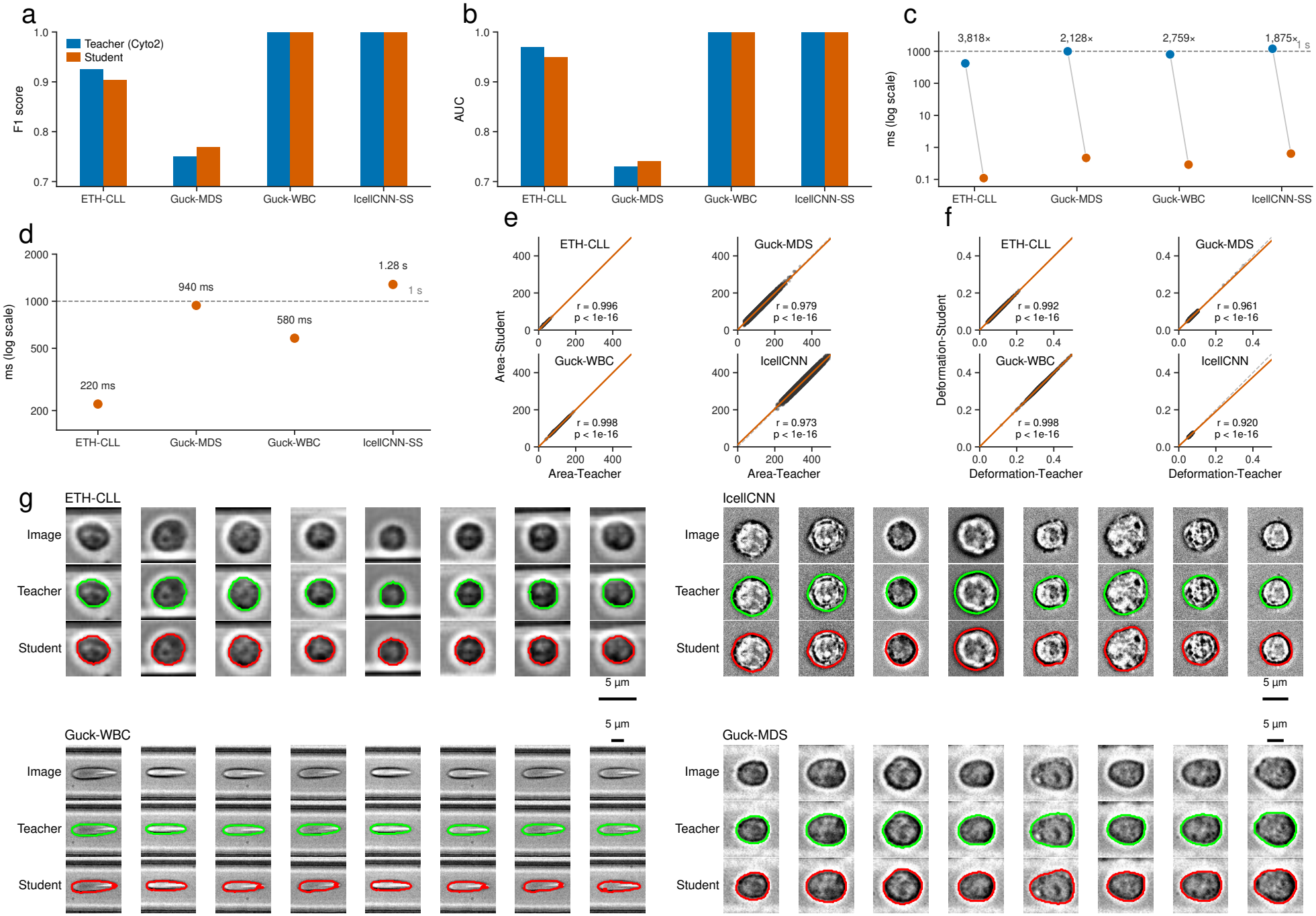
Distilled student models enable faster segmentation while preserving downstream performance. (a,b) Downstream classification performance using morphology features extracted from teacher- and student-derived masks, shown as F1 score (a) and AUC (b) across datasets. (c) Per-image inference time for the Cyto2 teacher and selected student models, shown on a logarithmic scale. The student models reduced per-image inference time by more than three orders of magnitude across all datasets. (d) Total runtime required by each selected student model to segment 2,000 images. All selected students processed 2,000 images in approximately 0.2–1.3 s, with an average runtime of approximately 0.8 s across the four datasets; the dashed line indicates 1 s. (e,f) Agreement between teacher- and student-derived morphology measurements for cell area (e) and deformation (f). Pearson correlation coefficients and corresponding *p*-values are shown for each dataset. (g) Representative brightfield images together with teacher and student segmentation contours across the four datasets. Teacher contours are shown in green and student contours in red. Scale bars represent 5 *µ*m. Additional morphology comparisons, including aspect ratio and solidity, are provided in the Supplementary Information.

### 2.5 Assessment of morphology preservation by student models

To examine the preservation of relevant morphological features directly, we compared the two most informative morphology features extracted from teacher and student masks: area and deformation. The corresponding teacher- and student-derived measurements were highly correlated across all datasets (*r* = 0.920–0.998; all *p* < 1 × 10^−16^), indicating strong agreement between teacher- and student-derived data (Fig. 4e–f). Such close agreement indicates that the lightweight student models retain the morphology information most relevant for downstream analysis despite their much smaller size. Thus, even when minor differences in pixel-level segmentation are present, the distilled students preserve the cell-size and shape information required for feature-based cytometry analysis. Additional comparisons of aspect ratio and solidity showed similarly strong teacher–student agreement, consistent with the results observed for area and deformation, and are provided in the Supplementary Information. Further, across representative samples from all datasets, student-generated masks were visually consistent with the teacher masks and captured the essential cell contours despite the much smaller model size (Fig. 4g). Together with the quantitative feature-agreement analysis, these examples show that the student models reproduce the morphology needed for downstream analysis even when small contour-level deviations are present.

### 2.6 Classification performance of smaller Pareto-optimal models

We next assessed how aggressively the student architecture can be compressed without compromising downstream supervised-task utility. We hypothesized that cell features for downstream supervised analysis might be robustly preserved even for extremely simple student models. Specifically, we examined Pareto-optimal models smaller than the final student selected using the 95% Dice criterion. As shown in Fig. 5, these smaller models generally exhibited somewhat lower downstream F1 scores and AUC values. However, reductions were often small, indicating that meaningful classification remained possible even below the predefined segmentation-quality threshold. This suggests that downstream classification can remain robust to moderate reductions in pixel-level segmentation fidelity, provided that morphology descriptors used for classification, including cell area and related shape features, remain sufficiently preserved.

**Figure 5.**
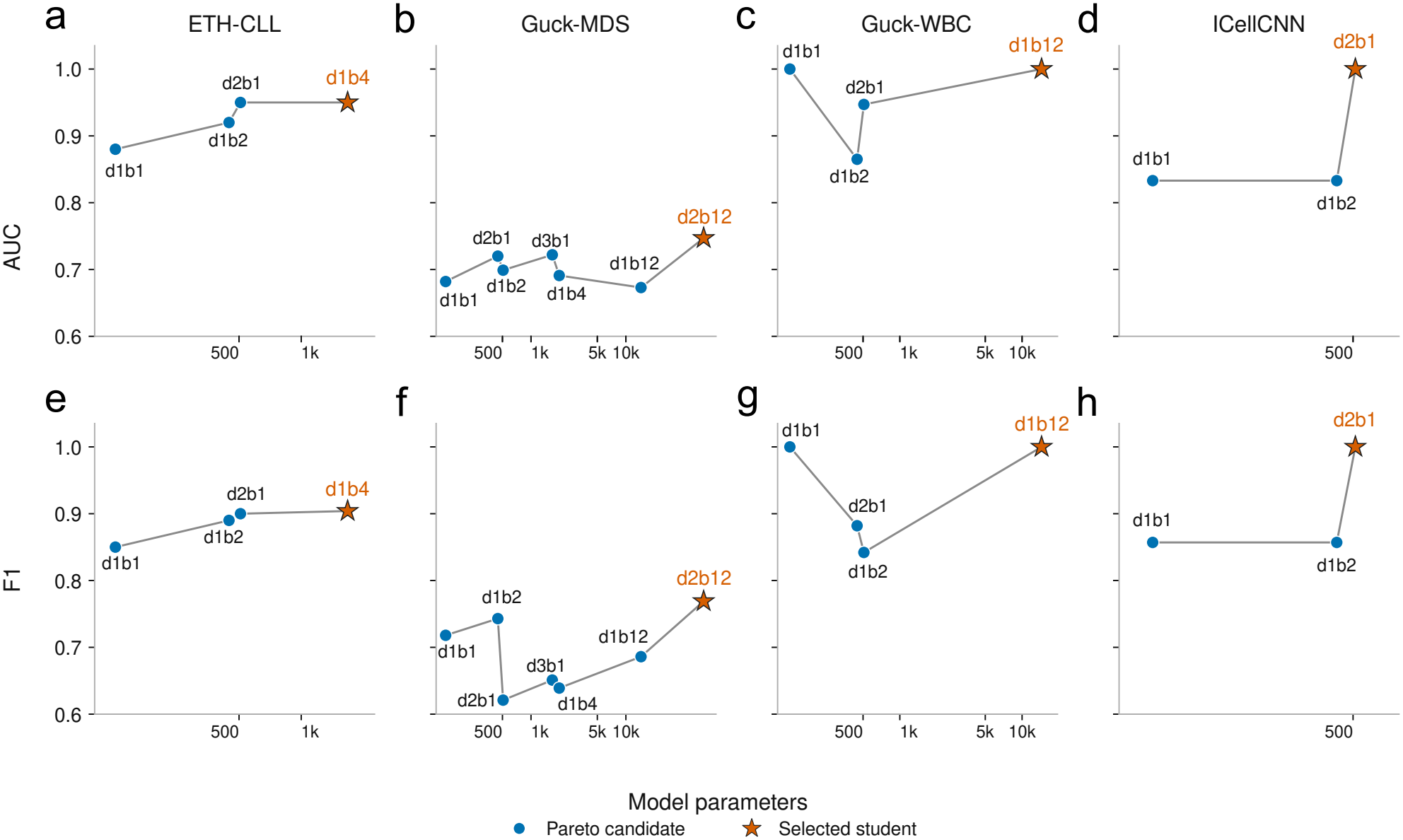
Downstream classification performance of Pareto-optimal student models smaller than the final selected student. Downstream AUC is shown as a function of student-model parameter count for (a) ETH-CLL, (b) Guck-MDS, (c) Guck-WBC, and (d) ICellCNN-SS. Corresponding downstream F1 score is shown for (e) ETH-CLL, (f) Guck-MDS, (g) Guck-WBC, and (h) ICellCNN-SS. Blue circles indicate Pareto-optimal candidate models smaller than the final selected student, while gray lines connect successive candidates to illustrate changes in downstream performance with increasing model size. Orange stars indicate the final student models selected using the 95% Dice criterion. Across datasets, reductions in model size did not always result in proportional losses in downstream classification performance, indicating that useful classification performance can in some cases be retained by student architectures smaller than the final Dice-based selection.

These results further indicate that the 95% Dice threshold represents a conservative and practical operating point rather than a strict requirement for downstream utility. In several settings, even the smallest Pareto-optimal model retained sufficient information for informative downstream classification, although the extent of this robustness varied across datasets. Accordingly, depending on computational constraints and application goals, useful downstream performance may still be achieved without enforcing an explicit Dice-based cutoff, making very small Pareto-optimal students viable candidates for real-time applications involving supervised cell identification.

## 3 Discussion and Outlook

We have introduced CytoTSeg, a teacher–student framework for cell segmentation in imaging flow cytometry applications. Across four public cytometry datasets, distilled student models retained near-teacher segmentation quality while reducing model complexity and inference time by several orders of magnitude. Importantly, the resulting masks preserved the morphology information required for downstream phenotyping and classification, demonstrating that substantial model compression can be achieved without compromising practical analytical utility.

These findings suggest that high-throughput cytometry workflows do not necessarily require a trade-off between segmentation performance and computational efficiency. Instead, segmentation capability can be transferred from powerful generalist models to compact architectures that operate at real-time speeds, while preserving the cell-size and shape information required for downstream analysis. More broadly, our results confirm that teacher–student distillation provides a practical route toward scalable and annotation-efficient segmentation in image-based cytometry. Importantly, the teacher selected in this study should not be interpreted as a universally optimal choice for all cytometry applications. Rather, the teacher-selection stage is intended to identify the most suitable segmentation source for a given imaging setting. Consequently, applying CytoTSeg to a new dataset may result in the selection of a different teacher model and student architectures, as segmentation methods may vary in performance depending on image characteristics, cell morphology, and acquisition conditions.

From a practical perspective, real-time segmentation opens new opportunities for real-time image-based cytometry workflows. For example, in the Sézary syndrome setting, rapid segmentation and morphology extraction could support on-the-fly identification of candidate Sézary cells for downstream sorting and molecular characterization, such as single-cell RNA sequencing. Similarly, deformability-cytometry applications involving chronic lymphocytic leukemia and myelodysplastic syndrome could benefit from immediate morphology assessment and automated analysis during data acquisition. These examples illustrate how efficient segmentation may become an enabling component of future closed-loop cytometry systems, in which image acquisition, cell identification, and downstream clinical decisions occur in real time. Notably, the selected students (1,284–9,672 parameters) are comparable in size to networks that have already been deployed on FPGA hardware for real-time cytometry [24], suggesting that CytoTSeg-derived models could be integrated into such closed-loop systems.

Whilst the proposed framework performed robustly across diverse datasets, several practical considerations remain. First, the performance of CytoTSeg depends on the availability of a suitable teacher model. Importantly, the teacher selected in this study should not be considered universally optimal, since segmentation performance can vary with the characteristics of the imaging domain. Differences in boundary contrast, background complexity, intracellular texture, cell morphology, and the presence of neighbouring objects may influence the relative performance of different segmentation models. Accordingly, when CytoTSeg is applied to a new imaging domain, candidate teacher models should first be evaluated empirically on a representative set of human-annotated images, as performed in this study, and the best-performing model can then be used to generate pseudo-labels for student training.

Future work will explore the integration of complementary knowledge from multiple foundation-model segmentation approaches into a unified and more efficient framework. Rather than relying on a single teacher model, future strategies are likely to combine the strengths of models that excel under different imaging conditions and subsequently compress this knowledge through model-merging, pruning, or layer-selection approaches. Such a framework could retain the broad generalization capabilities of foundation models, while substantially reducing computational complexity. Ultimately, this may enable the development of a compact yet versatile segmentation model capable of robust performance across a wide range of IFC and DC image types, thereby reducing the need for data-specific teacher selection and further simplifying deployment in high-throughput cytometry applications. To conclude, CytoTSeg demonstrates that teacher–student distillation can bridge the gap between segmentation accuracy and deployment efficiency, providing a promising foundation for future real-time and high-throughput cytometry workflows.

## 4 Materials and Methods

### 4.1 Datasets

The proposed framework was evaluated on four publicly available cytometry datasets spanning different imaging modalities, acquisition platforms, biological samples, and disease contexts. These datasets included imaging flow cytometry (IFC), real-time deformability cytometry (RT-DC), and viscoelastic deformability cytometry (vDC) experiments. Collectively, they covered various clinical and biological applications, including Sézary syndrome, chronic lymphocytic leukemia, myelodysplastic syndrome, and heterogeneous white blood cell populations [6, 10, 27, 28]. The inclusion of multiple cytometry modalities and disease settings enabled assessment of the framework across a broad range of imaging conditions, cell morphologies, and analytical scenarios. Dataset characteristics are summarized in Table 1.

**Table 1.** Overview of the four public cytometry datasets used in this study, including biological context, cytometry modality, patient numbers, and average image counts per patient.

| Dataset name | No. of patients | Avg. images per patient | Biological context | Cytometry modality |
|---|---|---|---|---|
| ETH-CLL | 20 | 2,000 | Chronic lymphocytic leukaemia (CLL) | Viscoelastic deformability cytometry (vDC) |
| Guck-MDS | 38 | 1,000 | Myelodysplastic syndrome (MDS) | Real-time deformability cytometry (RT-DC) |
| Guck-WBC | 15 | 10,000 | Pediatric oncology | Deformability cytometry |
| ICellCNN-SS | 9 | 2,500 | Sézary syndrome (SS) | Imaging flow cytometry (IFC) |

### 4.2 Student-model selection and segmentation metrics

Images were converted to grayscale where required and normalized by clipping intensities to the 1st and 99th percentiles followed by rescaling to the [0, 1] range. Before student training, teacher-generated instance masks were filtered object-wise using morphology-based criteria adapted to the image scale and expected morphology of intact cells in each dataset. For each segmented object, cell area was quantified as the number of foreground pixels contained within the mask, while deformation and aspect ratio were derived from the external contour. Objects falling outside the expected morphological range were removed using dataset-specific criteria informed by prior biological knowledge of the characteristic cell size and shape in each dataset. Markedly undersized objects were treated as debris-like detections, whereas excessively elongated objects were considered likely segmentation artifacts and excluded. For the CLL study, additional border-based filtering was applied to remove large or elongated segmentation artifacts associated with the image boundaries. Objects passing these criteria were retained as pseudo-labels for student-model training. In the following formulas, *A* and *P* denote the contour area and perimeter, respectively, while *a*_major_ and *a*_minor_ denote the major and minor axes of the fitted ellipse. When ellipse fitting was not possible, the corresponding long-to-short side ratio of the minimum-area bounding rectangle was used.

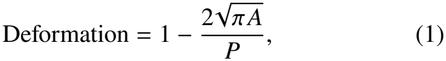

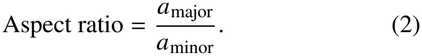

To determine how far the student architecture could be reduced while maintaining useful segmentation quality, lightweight U-Net-style [14] encoder–decoder networks were explored by varying network depth from one to four levels and the number of base feature channels from 1 to 32. Each encoder level comprised two 3 × 3 convolutional layers, each followed by Group Normalization [29] and a LeakyReLU activation, followed by 2 × 2 max pooling; the number of feature channels increased with network depth. The decoder used 2×2 transposed convolutions for upsampling, concatenation with the corresponding encoder skip connection, and the same two-convolution block, followed by a final 1×1 convolution producing the segmentation output. Models were trained using the Adam optimizer [30] with an equal-weight combination of weighted binary cross-entropy and Dice loss for up to 100 epochs, with cosine learning-rate decay and validation-based early stopping. Original image dimensions were retained, with padding applied only when required by the network downsampling path, and modest geometric and intensity augmentations were applied during training.

Student-model selection was performed using a multi-objective optimization strategy in which segmentation quality and model compactness were considered jointly. Architecture and training configurations, including network depth, base feature width, batch size, learning rate, weight decay, and augmentation scheme, were explored during optimization and evaluated using validation Dice score and trainable parameter count. Batch sizes between 32 and 512, learning rates between 5 × 10^−5^ and 2 × 10^−4^, and weight-decay values between 10^−5^ and 10^−3^ were considered. For each dataset, 15% of the available training data were reserved for validation, while the held-out test set was used only for final evaluation. A fixed random seed of 333 was used for student-model optimization and training. Rather than selecting only the model with the highest segmentation score, the aim was to identify the smallest architecture that retained strong segmentation performance. Dice score was used as the primary criterion during training and model selection, and the final student was selected from the Pareto-optimal candidates using a predefined quality threshold (95% of the best student Dice score). In this way, the optimization explicitly targeted the trade-off between accuracy and efficiency required for high-throughput deployment [31].

As mentioned, segmentation performance was evaluated primarily using Dice score and intersection over union (IoU), both of which quantify the overlap between predicted masks and reference masks, with higher values indicating better agreement [32]. Their definitions are given by the formulas below.

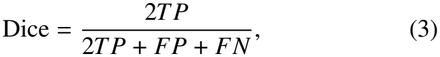

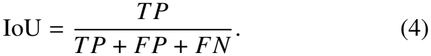

In these expressions, TP, FP, and FN denote true positives, false positives, and false negatives, respectively. Here, TP corresponds to pixels correctly assigned to the cell region, FP to background pixels incorrectly predicted as cell pixels, and FN to cell pixels missed by the prediction. Computational efficiency was assessed using inference time in milliseconds per image.

### 4.3 Runtime benchmarking

Computational efficiency was assessed using inference time in milliseconds per image. To ensure a fair comparison, all runtime measurements were performed under identical hardware conditions. Benchmarks were conducted on a system equipped with an NVIDIA RTX A6000 GPU and 128 GB RAM, and the reported runtimes and speedups are based on GPU inference, which is the most relevant setting for optimized batching and high-throughput image processing. For the 2,000-image benchmark, runtime was measured end-to-end and included image loading, transfer to the GPU, and all processing steps required to generate the final segmentation masks. Comparable acceleration trends were also observed in CPU-based evaluation, indicating that the efficiency advantage of the student models was not restricted to a single hardware backend. However, because GPU-based processing represents the more favorable hardware setting for efficient image analysis, all reported runtime measurements are based on GPU inference.

### 4.4 Downstream feature extraction and classification

For downstream analysis, contour-based morphological features were extracted from the segmented cell masks. These features included measurements related to cell size, shape, and deformability, such as area, perimeter-derived deformation, aspect ratio, and solidity. The extracted single-cell features were then aggregated at the patient level using summary statistics, including the mean, median, standard deviation, and coefficient of variation, to form one feature vector per patient for classification [7, 33–35]. In addition, several standard machine-learning classifiers were evaluated, including logistic regression, support vector machines, and random forests, to identify the models best suited to the patient-level morphology data. These methods were intentionally chosen as simple and widely used classifiers, because if the segmentation masks preserve informative morphology features, then meaningful downstream prediction should already be achievable without relying on highly complex predictive models. Feature selection and model assessment were carried out within a nested cross-validation framework [36]. Downstream performance was evaluated using the F1 score and the area under the receiver operating characteristic curve (AUC), where the F1 score is defined by the formula below.

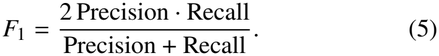

In the F1 definition, precision denotes the fraction of predicted positive samples that are correct, whereas recall denotes the fraction of true positive samples that are correctly identified. The F1 score therefore reflects the balance between precision and recall. Classification performance was additionally evaluated using the AUC, which measures the ability of the classifier to distinguish between classes across decision thresholds. This downstream analysis therefore assessed not only whether the lightweight student preserved segmentation quality, but also whether the resulting masks remained sufficiently informative for clinically relevant supervised tasks [37, 38].

Within the nested cross-validation framework, candidate morphology features were ranked using univariate ANOVA F-tests, and the number of retained features was selected from 5, 10, 20, or all available features during the inner cross-validation loop. Selected features were standardized before classification. Three standard classifiers were evaluated: random forest, support vector machine, and logistic regression. Model selection and performance estimation were performed using stratified nested cross-validation with three outer folds and two inner folds, using a random state of 42 [36, 39].

## Data and code availability

All code required to reproduce the analyses in this study is available in the project GitHub repository, which also includes links and information for accessing all datasets used in this work: https://github.com/pourialaghayee/CytoTSeg.

## Acknowledgements

S.P.L. and S.D. were supported by the NEXTSCREEN project, funded by the European Union’s Horizon Europe research and innovation programme through the Marie Skłodowska-Curie Doctoral Networks grant agreement No. 101119729. S.P.L. gratefully acknowledges support from the International Max Planck Research School for Intelligent Systems (IMPRS-IS). We thank Sepideh Babaei and Sebastian Bischoff for excellent technical support and the members of the Claassen Group for valuable discussions and feedback throughout this work.

