## Supplementary Information for "CytoTSeg: Efficient Segmentation for Single-Cell Imaging Cytometry via Teacher–Student Learning"

This Supplementary Information provides additional analyses supporting the findings presented in the main manuscript. To maintain clarity and focus in the main figures, detailed segmentation benchmarking and extended morphology-feature comparisons are presented here. To maintain clarity and focus in the main figures, detailed segmentation benchmarking and extended morphology-feature comparisons are presented here. These supplementary analyses further support teacher-model selection and provide additional evidence that the distilled student models preserve morphology information relevant for downstream analysis.

### Supplementary analysis of teacher-model selection

To support the teacher-model selection summarized in Figure 2, Supplementary Figure 1 provides an extended overview of segmentation performance across all evaluated candidate models and datasets. Specifically, it shows the detailed per-dataset Dice and intersection over union (IoU) results for ETH-CLL (A), Guck-MDS (B), Guck-WBC (C), and ICellCNN-SS (D). Together, these results further support the selection of Cellpose Cyto2 as the teacher model for the subsequent distillation framework.

### Supplementary analysis of morphology agreement with expert annotations

To further support the morphology agreement analysis presented in Figure 2, Supplementary Figure 2 shows additional comparisons between morphology features extracted from Cyto2 masks and expert-annotated ground-truth masks. Specifically, it presents the agreement for aspect ratio and porosity across the four datasets. While the main figure highlights area and deformation as the most informative descriptors for capturing the key aspects of morphology, these additional features provide further evidence that the selected teacher model preserves relevant morphology information across datasets. All comparisons showed strong agreement between measurements.

### Supplementary analysis of student-model morphology preservation

To complement the results shown in Figure 4, Supplementary Figure 3 provides additional teacher-student comparisons for morphology features not included in the main figure. While the main manuscript emphasizes area and deformation as the two most informative features distinguishing IFC and DC datasets, Supplementary Figure 3 presents the corresponding comparisons for aspect ratio and porosity across datasets. These results further demonstrate that the distilled student models preserve a broader range of morphology descriptors beyond those emphasized in the main manuscript. All comparisons showed strong agreement between measurements.

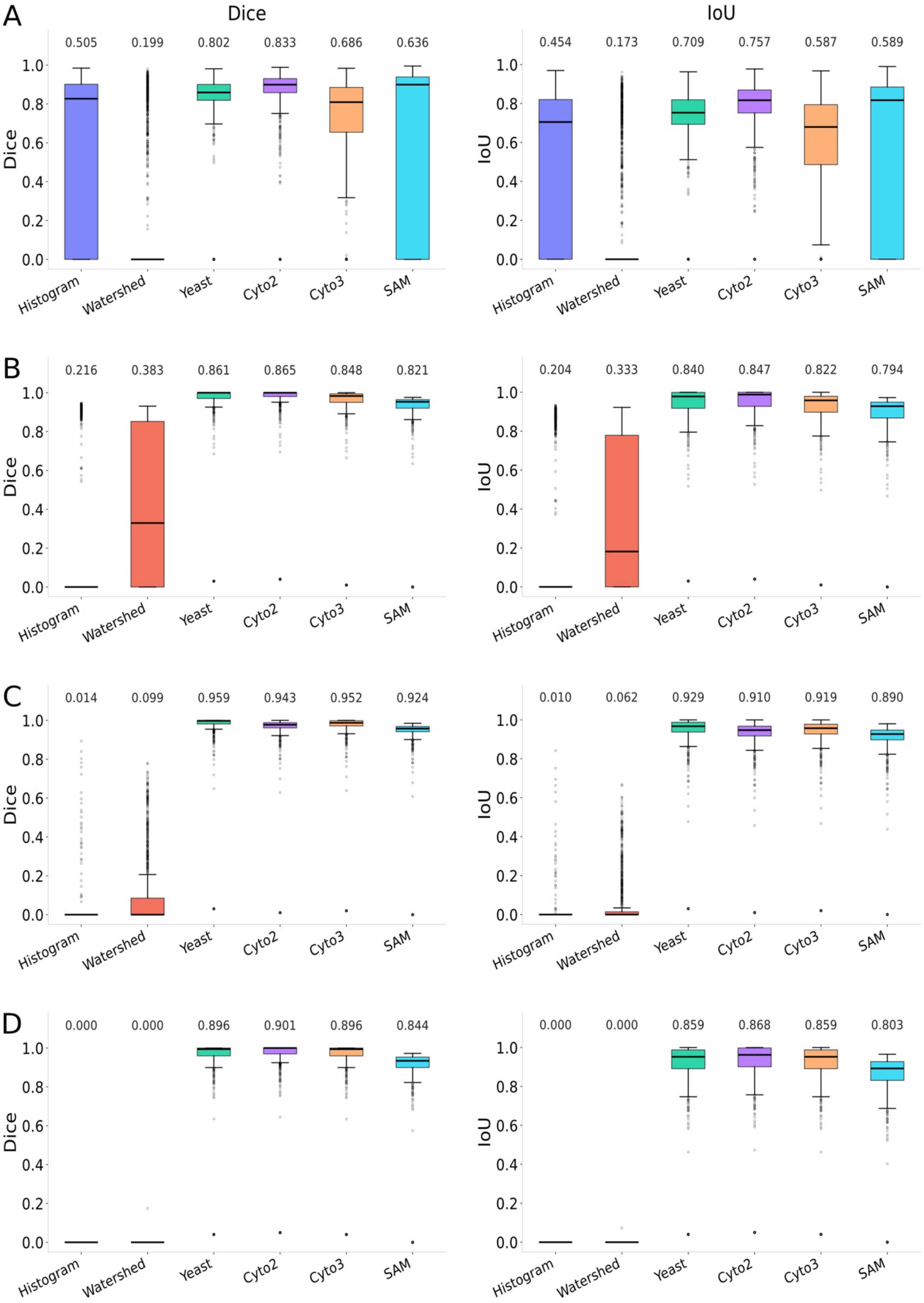



*Supplementary Figure 1 Extended per-dataset Dice and IoU benchmarking for candidate teacher models.*

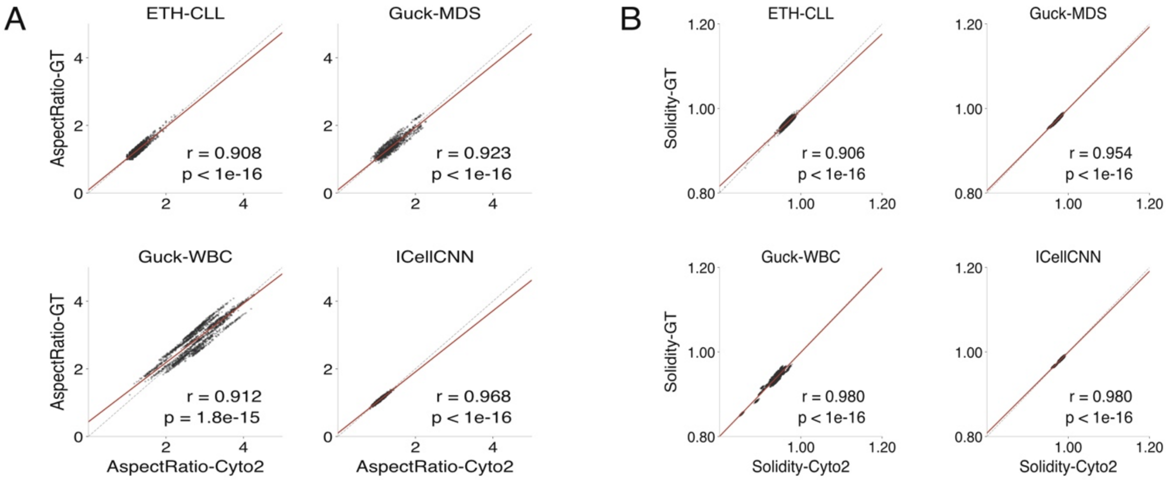


*Supplementary Figure 2 Additional morphology agreement between Cyto2-derived and ground-truth features.*

*(A) Aspect ratio. (B) Solidity.*

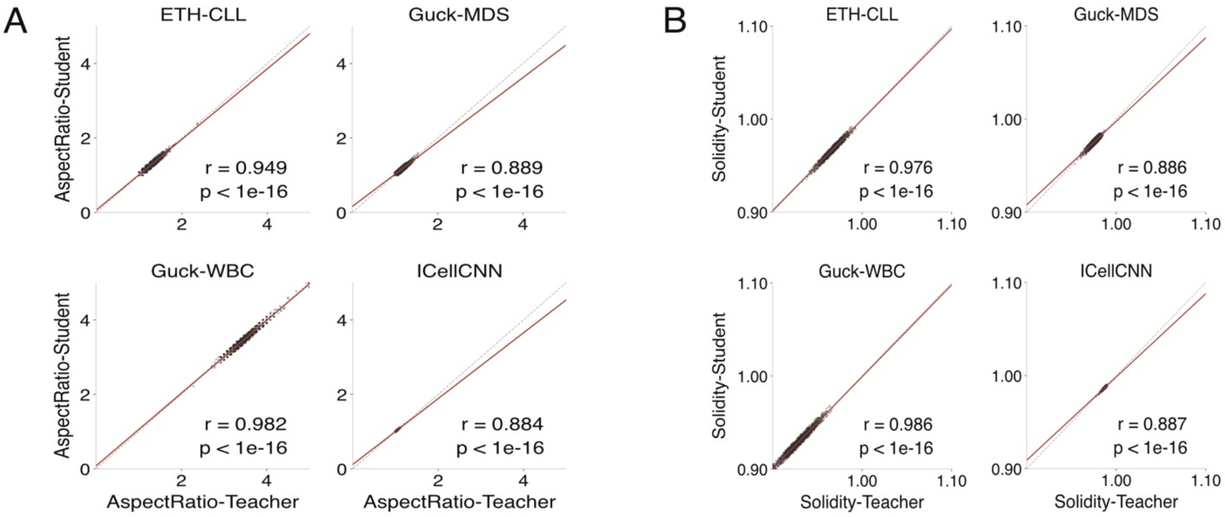


*Supplementary Figure 3 Additional teacher-student agreement for aspect ratio and solidity across datasets.*

*(A) Aspect ratio. (B) Solidity*
